# Structures of human adenoviruses D36 and D56 provide insights into adenovirus diversity and cement protein networks

**DOI:** 10.64898/2026.11.25.769168

**Authors:** Marie N. Sorin, Pravin Kumar, Katarina Danskog, Annika S. Hinz, Karim Rafie, Niklas Arnberg, Lars-Anders Carlson

## Abstract

83 out of 118 human adenoviruses (HAdVs) belong to species D, which includes respiratory viruses, recombinants associated with rare, fatal neonatal infections, and viruses developed as vectors for clinical applications. The structural basis for variability in capsid-host interactions, and the complex network of cement proteins stabilizing the inner face of the capsids are incompletely understood. We report cryo-EM structures of HAdV-D36 and HAdV-D56 at 2.5 and 2.6 Å resolution, respectively. Capsid surface features are well resolved, allowing structural comparisons of hypervariable regions. A near-complete assignment of inner cement proteins reveals novel capsid interactions for proteins IIIa, VI, VII, and VIII, the last of which is assigned to a conserved, hexon-interacting peptide previously thought to be protein V. These near-complete maps of two HAdV-D capsids may inform vector design and provide a reference for the role of individual proteins in virion assembly and disassembly.

## INTRODUCTION

Adenoviruses (AdVs) frequently infect humans, causing diseases in airways, eyes, and intestines but also in the liver, urinary tract, and/or adenoids (*1*, *2*). Lethal and life-threatening diseases are relatively common in immunocompromised individuals (*3*). 118 distinct human AdV (HAdV) types have been identified and are classified into seven species (A to G) (*4*, *5*). More than two thirds of all HAdVs are classified in species D (HAdV-D, *Mastadenovirus dominans*). HAdV-D36 is a common human pathogen but unusual in that it displays a broad species specificity that is uncommon among other HAdVs, alters obesity-related metabolite levels, and is associated with obesity in humans (*6–8*). Species D HAdVs are also approved and/or explored as vaccine vehicles to protect against severe infectious diseases such as COVID-19 and Ebola (*9*, *10*) as well as for treatment of, e.g., cancer (*11*, *12*). Recent efforts include a vector candidate based on HAdV-D56, which exhibits a rare but pronounced specificity for heart and muscle-specific receptors (*13*). Despite the diversity, abundance and medical relevance of wild-type species D HAdVs, our knowledge of their structures and their intraspecies structural variation has significant gaps.

AdVs are non-enveloped, icosahedral viruses (90-100 nm in diameter) with a ∼35-kilo-base pair, double-stranded DNA genome (*14–24*). 240 trimers of the main capsomer hexon – organized to give the virion a *pseudo T* = 25 symmetry – encapsidate the viral genome together with 12 pentons located at each of the 12 vertices (Fig. 1A). Each penton consists of five copies of the penton base subunit, creating an assembly with five-fold symmetry, which anchors the N-terminal tails of the protruding, homotrimeric fiber that thus attach to the capsid in a symmetry-breaking manner (*25–27*). In addition to these major capsid proteins, a number of so-called minor capsid proteins (also called cement proteins) play important roles in capsid assembly, stabilization and entry (*28–30*). The only minor capsid protein exposed on the capsid exterior is IX, whereas IIIa, VI, and VIII are found on the inner face of the capsid (*15*, *22–24*, *31–35*). In addition to these major and minor capsid proteins, several core proteins interact with the viral DNA in the capsid lumen (*36*). Core proteins V and VII have been suggested to bind directly to the inner face of the capsid (*22*, *32*). In addition to the elaborate and still incompletely understood minor protein organization in the infectious mature virion, adenoviruses are formed as immature particles that undergo a proteolytic maturation catalyzed by the adenovirus protease (AVP). Several minor capsid and core proteins that are cleaved inside the capsid have distinct structures in the immature and proteolytically matured virion (*34*, *35*). To date, two species D HAdVs types (out of 83 in total) have been structurally determined to a resolution allowing model building: HAdV-D26 (*20*, *23*) and D10 (*24*).

**Figure 1:**
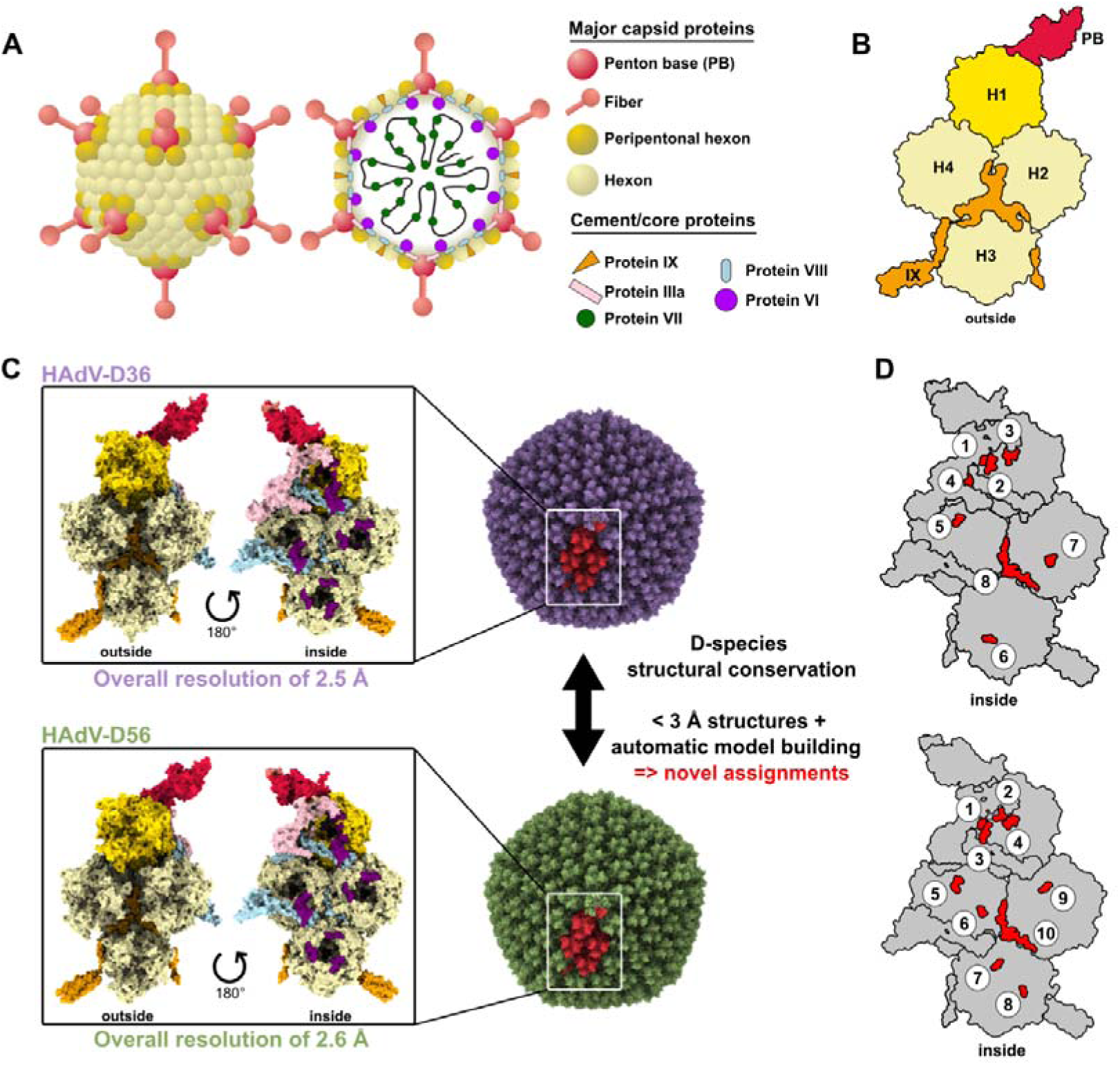
Sub-3 Å structures of human adenoviruses D36 and D56. **(A)** Schematic representation of the capsid structure of human adenovirus species D. **(B)** Schematic representation of the asymmetric unit (ASU) viewed from the capsid outside. PB, penton base; IX, protein IX, H1-4, hexons 1-4, where H1 is the peripentonal hexon. **(C)** Electron density maps of HAdV-D36 in purple and HAdV-D56 in green with ASU highlighted in red, surface representations of the atomic model of the ASU, colored according to the panel (A) legend. **(D)** Schematic representations of the ASUs highlighting, in red, newly resolved peptides for each virus.

The proofreading DNA-dependent DNA polymerases of viruses such as AdV make relatively few mistakes as compared to RNA viruses. Hence, AdVs have evolved other mechanisms to evade the acquired immune defenses of their hosts as compared to RNA viruses that circumvent this defense by genetic drift. A striking feature of AdVs is that neutralizing antibodies can target all three major AdV capsid proteins (*37–39*). HAdVs – in particular those within species D – have evolved a unique capacity to recombine to enable new combinations of entire (or parts of) penton bases, hexons, and fibers (*40*). Strikingly, most if not all of these recombinations occur between HAdVs belonging to the same species. HAdV-D56 for example contains a penton base with segments from D9 and D26, a hexon with segments from D15 and D29, and a fiber that is almost identical to that of D9 (*41*, *42*). HAdV-D36 stands out in that the capsid proteins are unique to D36 and there is no evidence of recombination in the hexon– and penton base-encoding genes, but the fiber gene contains a shaft domain that is close to several other D types and a unique, very different knob domain (*42*). This recombination mechanism is thus analogous to influenza A viruses’ genetic shift through exchange of genome segments. Supported by rare point mutations (drift) in the genes encoding these three proteins, HAdVs have evolved to effectively generate new types that are insufficiently recognized by the immunological memory generated from previous infections.

To expand our structural understanding of the large and diverse species D HAdV group, we used cryo-electron microscopy (cryo-EM) to determine the structures of the mature HAdV-D36 and D56 virions to 2.5 and 2.6 Å resolution, respectively. The high resolution, combined with automated model building and the comparison of two structures, allowed us to map sites of divergence in the major capsid proteins that are main targets of the acquired immune defense, and to revise the structural assignment of minor capsid proteins on the inner capsid face, including novel, conserved interaction sites for proteins IIIa, VI, VII and VIII.

## RESULTS

### Overall structures of HAdV-D36 and HAdV-D56

Using single particle cryo-EM, we determined the structures of HAdV-D36 and HAdV-D56 to 2.5 Å and 2.6 Å resolution, respectively (Fig. 1A-C, Fig. S1). The high resolution of these large virions maps was achieved by a combination of per-particle motion correction, CTF refinement, and finally Ewald sphere correction as implemented in RELION, extending them from ∼3.8 Å to the final resolutions (Fig. S1) (*43*, *44*). The D56 data were initially collected to study the interaction with its cell-surface receptor CD46, but the CD46 density in the final map was very weak, indicating substoiciometric binding, and the D56 map was thus interpreted as an apo structure (Fig. S2). Except for the fibers, the sub-3 Å resolution was achieved virtually throughout the capsid, which allowed us to build and refine models of the asymmetric unit (ASU) with the support of the automatic protein identification and model building software ModelAngelo (*45*). Both ASUs have similar overall organization: one copy of penton base forming a homopentamer at the five-fold symmetry axis with penton base copies from neighboring ASUs, four homotrimers of hexon proteins, a network of interacting protein IX copies, and several cement proteins present on the inner face (Fig. 1C). The outer capsid face contained no unknown polypeptide chains. However, the higher resolution structures allowed us to confidently localize eight and ten new or previously unassigned peptide chains on the inner face of the HAdV-D36 and HAdV-D56 ASUs, respectively (Fig. 1D). In most cases, we were able to identify these new chains, as described below.

### Comparison between D36 and D56 major capsid proteins allows identification of variable and surface-exposed features

The outer face of adenovirus capsids is generally highly conserved, but divergent structural features are critical for interactions with host-cell receptors and immune molecules – and thus to tropism. To identify such variable outer capsid features within species D human adenoviruses, we carefully compared our structures of HAdV-D36 and HAdV-D56 with respect to the surface-exposed proteins hexon, penton base, and fiber.

The hexon proteins of both viruses share 90% sequence identity, and the structures have an overall Cα root-mean-square deviation (RMSD) of 0.83 Å (Fig. 2A). Except for smaller, assembly-related differences in the buried part of the hexon, major differences between D36 and D56 were found in surface-exposed hypervariable regions (HVRs). Seven HVRs have been characterized across adenovirus hexons, and we found structural differences between D36 and D56 in five HVRs: 1, 2, 4, 5, and 7 (Fig. 2A, Fig. S3A) (*46*). We noticed that the sequence variability around HVR1 extends beyond the sequence typically described as HVR1 (residues ∼136-157 in D26) (*20*). Hence, we suggest extending the definition of HVR1, and in this paper refer to it as HVR1-ext (residues 136-170 in D36). In our structures, HVR1-ext, 2, and 5 were not fully resolved due to their flexible nature. HVR7 was only resolved completely in the HAdV-D56 structure, indicating that the loop is more flexible in HAdV-D36. HVR4 was resolved in both structures and shows a clear difference in loop structure (Fig. 2A).

**Figure 2:**
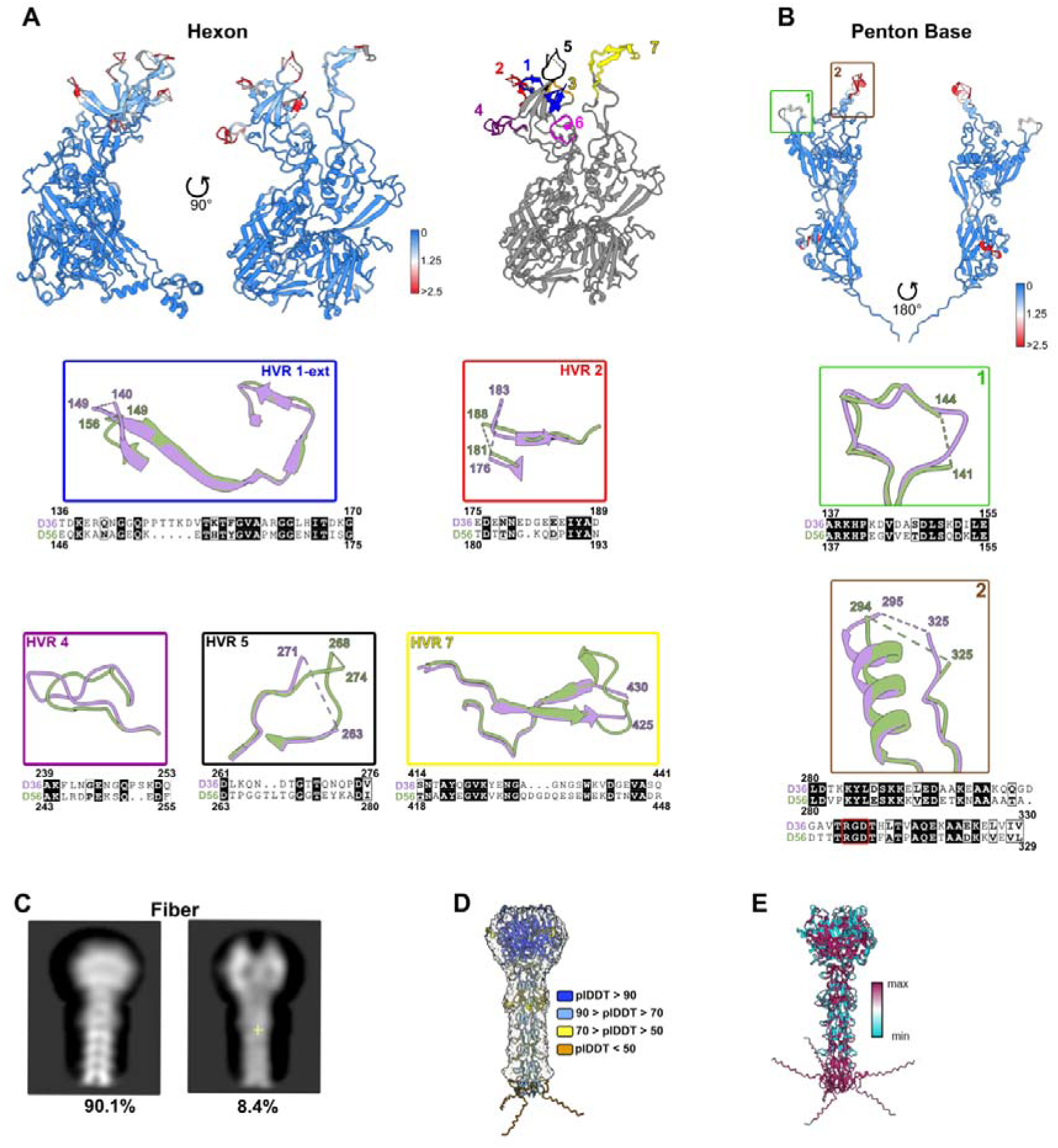
Structural variability on the exterior of the D36 and D56 capsids. **(A)** Superposition of hexon structures from HAdV-D36 and D56 colored according to RMSD in Å. Next to it, same representation of hexons highlighting the HVRs. Zoom in on HVRs (1-ext, 2, 4, 5, 7) are shown with HAdV-D36 in purple and HAdV-D56 in green, including sequence alignments. Dashed lines represent unbuilt sequence. **(B)** Superposition of penton base structures from HAdV-D36 and D56 colored according to RMSD with loops 1 and 2(RGD) indicated with boxes. Next to it, zoom in on these loops with HAdV-D36 in purple and HAdV-D56 in green. Dashed lines represent unbuilt sequence. Sequence alignments of the regions underneath. **(C)** Slice through the electron densities of the major and minor 3D class of the HAdV-D36 fiber, after localized reconstruction. Electron density is white. The class occupancy is indicated. **(D)** AlphaFold 3 predicted structure of the HAdV-D36 fiber fitted into the major class map from (C). **(E)** AlphaFold 3 predicted structure of the HAdV-D56 fiber, colored by sequence conservation between D36 and D56.

The penton base proteins of D36 and D56 have 93% sequence identity and indeed show similar global structure with an overall Cα RMSD of 0.91 Å. The localized structural differences are primarily found in two hypervariable loops: residues 137-155 (loop 1, Fig. 2B) and residues 280-330, which contain the canonical, integrin-binding RGD motif (loop 2, Fig. 2B). A third, small region found in the buried part of penton base also had higher RMSD between D56 and D36, despite having identical sequence (Fig. S3B).

Sequence identity falls to 64% when comparing the fiber proteins of D36 and D56, indicating their possible role in defining virus-specific traits. Due to their flexibility and icosahedral symmetry-breaking assembly, entire fibers have been challenging to resolve to high resolution. With the large D36 data set, we attempted to produce an improved fiber map from D36. However, despite extensive attempts using localized asymmetric reconstruction, fibers from a data set of more than 82,000 D36 virions never yielded structures better than ∼11 Å. However, 3D classification resulted in two classes with distinct differences already at the lower resolution: a majority (90.1 %) class in an expected conformation, and a minority class subset (8.4%) in which the receptor-binding fiber knob domain appears to be more open (Fig. 2C). We fitted an AlphaFold 3-predicted structure of the trimeric D36 fiber into the major class, with good overall agreement (Fig. 2D). Predictions of D36 and D56 were similar, with generally higher prediction confidence in the fiber knob than in the shaft region (Fig. S3C). Notably, the higher sequence variability between D36 and D56 fibers, as compared to the hexon and penton base, is distributed throughout the fiber, including exposed fiber knob loops and lower shaft regions (Fig. 2E).

In summary, the comparison between D36 and D56 major capsid protein structures reveals differences in exposed loops, which provide a structural and sequential framework supporting adenoviruses’ ability to change around these loops to avoid e.g. pre-existing neutralizing antibodies, and to interact with a large range of host factors that regulate infection and tropism.

### A conserved motif in the C-terminal domain of protein IIIa anchors it to the peripentonal hexon

We next turned our attention to the inner face of the capsid. Five copies of IIIa (one per ASU) sit under each vertex, interacting with the penton base to the peripentonal hexons. IIIa is composed of multiple domains: the N-terminal domain (NTD) bridging penton base and peripentonal hexon, a connecting-helix, an VIII-binding domain, a core-proximal domain, an appendage domain (APD), and a C-terminal domain (CTD) (Fig. 3A,C). In previous adenovirus structures of sufficient resolution, IIIa could universally be traced up to and including the core-proximal domain, and in some structures the APD was also resolved (*15*, *16*, *20*, *22–24*, *31–35*). However, the C-terminal ∼160 residues could not be built in any mature adenovirus structure, although a short motif was recently found to interact with uncleaved VIII in immature particles (*35*). Consistent with previous structures, we could trace IIIa up to the core proximal domain in both viruses. In D36, we could also build one more helix of the core-proximal domain as well as the APD (residues 310-396) (Fig. 3A-B). Notably, the linker between the core-proximal domain and the APD (residues 299-309) is not resolved in D36, consistent with previous structures with a resolved APD, D26 and C5 (*23*, *34*). The missing linker of 11 residues (299-309; ∼30 Å length) is only sufficient to place the APD next to the core-proximal domain on the same IIIa chain, not interacting with another copy of IIIa *in trans* (Fig. 3A-B).

**Figure 3:**
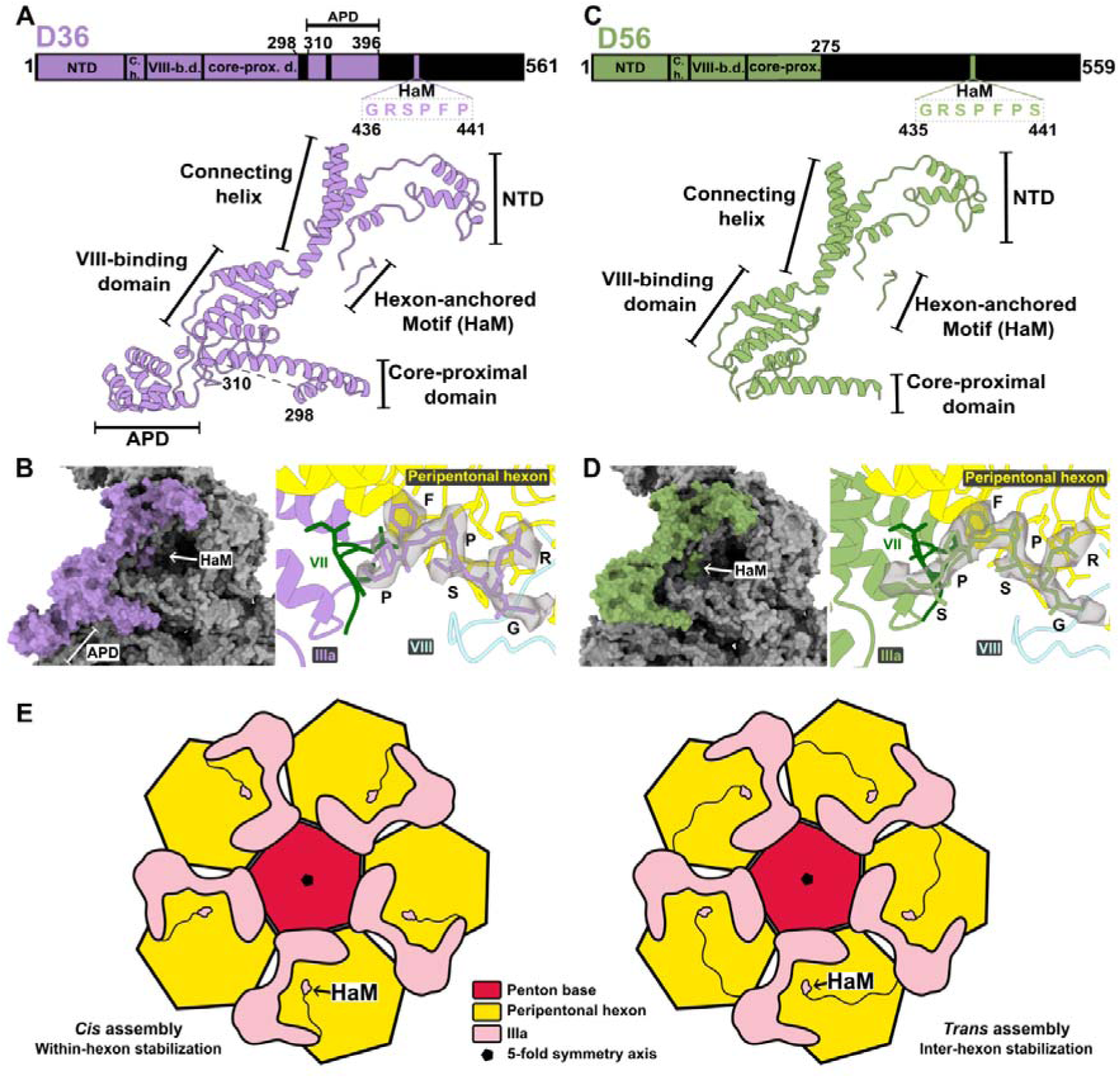
Hexon-anchored motif (HaM), a conserved IIIa motif anchored in the peripentonal hexon. **(A)** Domain diagram of D36 IIIa with unbuilt sequence in black. Below, cartoon representation of IIIa structure in the virion. **(B)**. Surface representation highlighting the position of IIIa on the inner face of the capsid. Next to it, zoom in on HaM as sticks in density, interacting with VII and peripentonal hexon shown as cartoons. **(C-D)** As A-B but for HAdV-D56. **(E)** Schematic showing two possible scenarios for the HaM’s capsid interaction with respect to the rest of IIIa.

In both structures, ModelAngelo attributed a hitherto unassigned density that interacts with the peripentonal hexon to a GRSPFP motif in the C-terminal domain of IIIa (D36: residues 436-441, Fig. 3A-B; D56: residues 435-441, Fig. 3C-D). When applying the same ModelAngelo approach to a published map of HAdV-C5, we identified a similar IIIa motif (PFP) in the same location (Fig. S4) (*32*). We refer to this motif as the Hexon-anchored Motif, HaM. The HaM localizes to a pocket formed by the N-terminus of VII and the peripentonal hexon. In detail, the PFP sequence is located between a single chain of VII, one peripentonal hexon chain (loop 50-56 and α-helix 26-35) and a neighboring peripentonal hexon chain (α-helix 616-626). The GRS sequence forms hydrogen bonds with the backbone of loop 50-56 of one peripentonal hexon chain. The HaM is preceded by sufficient linker to, in principle, allow interaction with the peripentonal hexon both *in cis*, and *in trans* with the neighboring peripentonal hexon. Due to the unresolved linker between APD and HaM, we cannot determine which it is, but in either case the HaM contributes additional interactions that further cross-link the capsid (Fig. 3E). Taken together, this adds new insights to how IIIa stabilizes the inner face of the capsid around the fivefold symmetry axes.

### The central peptide of protein VIII binds at a conserved position between the three non-peripentonal hexons

The higher resolution of our maps combined with automated protein identification further allowed us to revisit our previous assignment of a 24-residue chain on the inner face of the capsid. This chain, which appears across several human adenovirus species, is located in a groove formed by the three non-peripentonal hexons 2, 3 and 4 (Fig. 4A). In our previous structure of the enteric HAdV-F41, we suggested this chain to be V (*22*). Across our current maps of D36 and D56, the chain was, however, consistently predicted to be part of VIII. In the maturation of AdVs, AVP cleaves the precursor pVIII into NTD (D36/D56 residues 1-111) and CTD (D36/D56 residues 158-227), which associate with each other at the base of hexon 1 and 2 (Fig. 4A, Fig. S5A). The NTD and CTD are excised by two protease cleavages, separated by a 46-residue-long central peptide (Fig. 4B) (*47–49*). The chain at the interfaces of hexons 2, 3, and 4 corresponds to part of this excised central peptide (Fig. 4A). The fit displayed good confidence score across the D36 and D56 chains, and excellent visual fit to the densities (Fig. 4C-D). We also ran ModelAngelo on our previous enteric HAdV-F41 capsid map, which had an average resolution of 3.8 Å (*22*). The density around the peptide was visibly less detailed in the HAdV-F41 map, and the per-residue scores were lower, but the chain was also predicted to correspond to the VIII central peptide (Fig. 4E). The corresponding density in a published HAdV-C5 map, in which this chain was originally not assigned, was also assigned to VIII central peptide (Fig. S5B) (*32*). The built sequences from the central peptide have 100% identity between D36 and D56, and 82% and 80% identity between these sequences and HAdV-F41 and HAdV-C5, respectively (Fig. 4F). To independently test the identification, we used the alternative software FindMySequence (*50*), which concurred in the assignment of this chain to the central peptide of VIII in our structures (Table S2). In summary, this suggests a conserved role for the excised central peptide of VIII in stabilizing the hexon 2-3-4 interface at the inside of the mature capsid.

**Figure 4:**
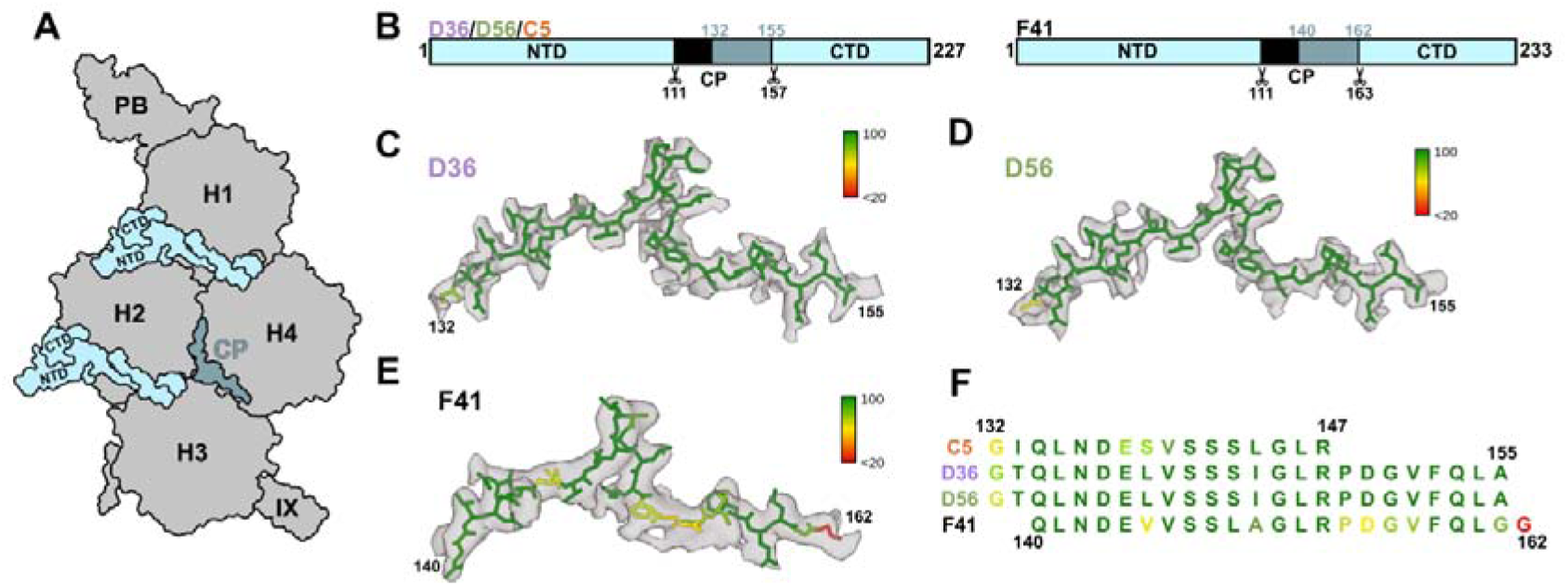
VIII central peptide (CP) binds a conserved position between the non-peripentonal hexons. **(A)** Schematic of the inner face of the ASU with parts of VIII in shades of blue. PB, penton base; IX, protein IX; H1-4, hexons 1-4; NTD and CTD, N– and C-termini of VIII; CP, VIII central peptide. **(B)** Domain diagrams of VIII for F41, C5, D36 and D56 with built sequence in light blue for NTD/CTD and darker blue for CP. **(C-E)** VIII-CP model in map density with residues colored according to ModelAngelo confidence score. (C): F41, (D): D36, (E): D56. **(F)** Sequence alignment of the VIII-CP for F41, D36 and D56 colored according to ModelAngelo confidence score (color scale as C-E).

### Additional fragments of proteins VI and VII form extensive interactions on the inner face of D36 and D56 capsids

We next turned our attention to the smaller cement/core proteins VI and VII. During virion maturation, the 234-residue precursor pVI is cleaved by AVP at two locations (33/34 and 223/224) (Fig. 5A). This separates a small N-terminal region, pVIn (1–33), which has previously been resolved in the hexon cavity on the inner face of the capsid, and a small C-terminal peptide (224–234), which acts as a viral protease cofactor, from the mature central fragment of VI, which had not previously been resolved in adenovirus structures (Fig. 5A) (*47–49*, *51*, *52*). Our structures present several chains of VI belonging to both pVIn and the central fragment of VI. We chose to interpret these chains in terms of four clusters, most of which appear in both viruses and in several places in the ASU of each virus (Fig. 5A). Broadly speaking, cluster 1 and part of cluster 2 had not been modeled in previous adenovirus structures (in Fig. 5A, novel chains are colored in brighter pink). Cluster 1 corresponds to residues from the VI central fragment (D36 residues 129-136; D56 residues 131-136; Fig. 5A) and is located in a cavity where the three hexon chains connect (Fig. S6A). Both viruses have cluster 1 in the peripentonal hexon (H1, see e.g. Fig. 5F for hexon numbering), whereas D36 has a second instance of cluster 1 in H4 where it also includes a smaller region from an additional VI copy (residues 133-136) (Fig. 5A). Cluster 2 is composed of pVIn, as described in previous structures (*20*, *22–24*, *32*, *33*), and a C-terminal part of the central fragment (Fig. 5A-B). At the base of the hexon, the chains of pVIn and the central fragment form a four-strand, four-chain antiparallel β-sheet together with VIII-NTD and VIII-CTD (Fig. 5B, Fig. S6B). pVIn then extends into the hexon cavity and ends in a specific hexon pocket which will be discussed below (Fig. S6B). Clusters 3 and 4 consist of individual pVIn chains that interact with the hexons in the pocket mentioned above, and at the base of the hexon, respectively (Fig. 5A, Fig. S6C). Together, these structures paint a more complete view of VI’s multiple interactions with the inner face of the capsid, including roles for the central fragment of VI.

**Figure 5:**
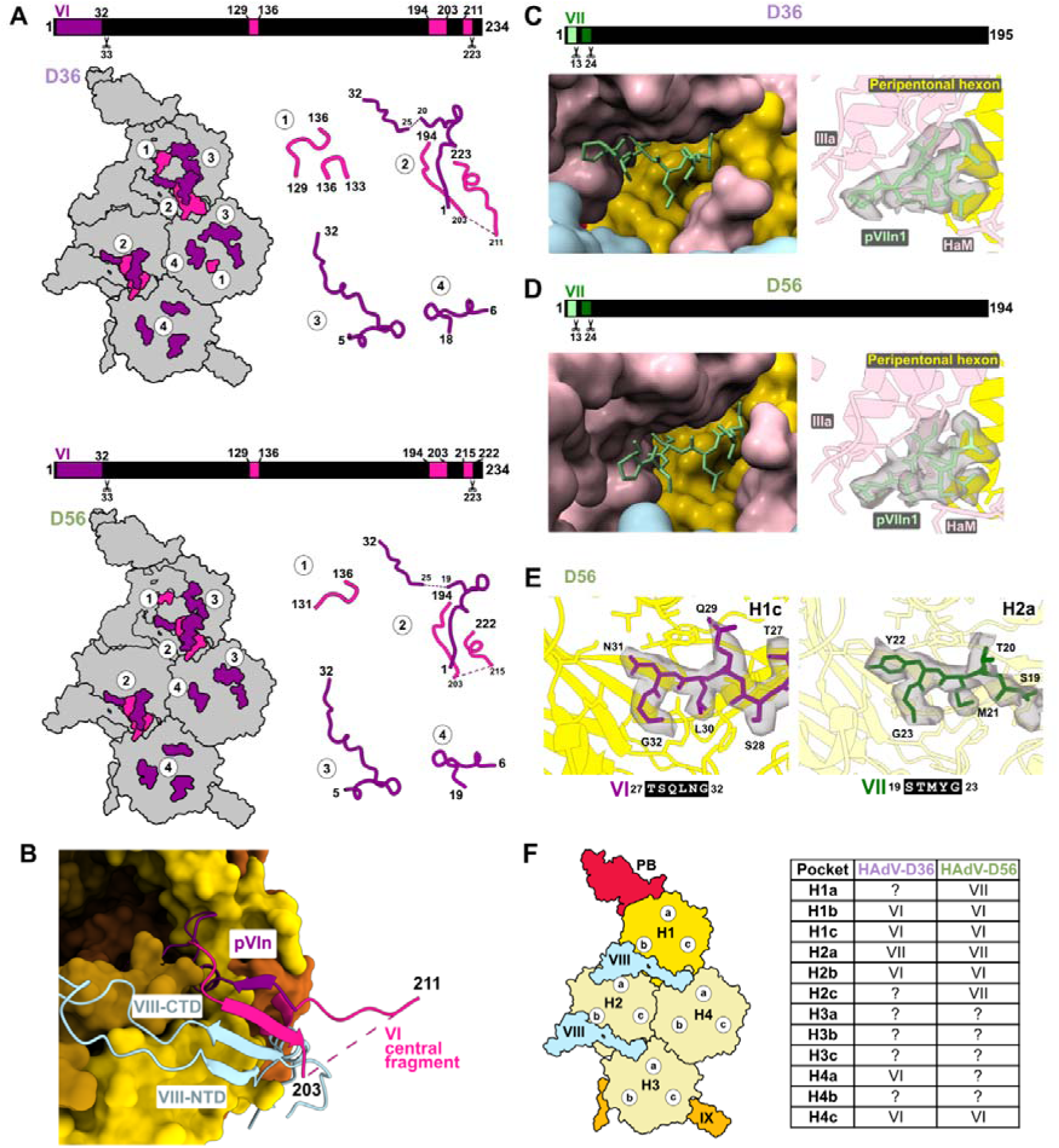
Proteins VI and VII form extensive interactions with the capsid inner face. **(A)** Domain diagrams of VI for both viruses, with unbuilt sequence in black. Schematics of the ASUs of both viruses highlighting built fragments of VI, and cartoon representations of the four numbered clusters. Purple represents previously reported structure and pink chains first reported here. **(B)** Details of cluster 2 interaction: pVIn (purple) and VI central fragment (pink) form a four-strand, four-chain beta sheet with VIII-NTD and CTD (blue). Peripentonal hexon (yellow, orange, brown) as surface representation. Dashed line, unbuilt sequence. **(C-D)** Domain diagrams of VII with built sequences in light green (pVIIn1) and dark green (pVIIn2). pVIIn1 as sticks in interaction with IIIa and peripentonal hexon (left panels), and the same view with map density for pVIIn1 (right panels). **(E)** Zoomed view of hexon pockets of D56 carrying either pVIn or pVIIn2, shown as sticks with map density with surroundings proteins as cartoons. Residues numbers refer to the pVIn and pVIIn2 sequences provided underneath. **(F)** ASU schematic showing the hexon pocket naming system. The table reports the content of each pocket for both D26 and D36. ?: density can be seen but not confidently assigned to a single species.

VII is an arginine-rich core protein involved in viral DNA condensation (*53*). Cleavage by AVP at two conserved sites releases two short peptides from its N-terminus: pVIIn1 (residues 1-13) and pVIIn2 (residues 14-24) (Fig. 5C-D) (*47*, *48*, *51*, *52*). While pVIIn2 has been localized in structures of species C and F adenoviruses (*31*, *32*), pVIIn1 has not been localized in any structure to date. In both D36 and D56, we identified pVIIn1 (residues 2-7) in a highly coordinated position between the peripentonal hexon, IIIa-NTD and IIIa-HaM (Fig. 5C-D). In D56, a pVIIn2 fragment (residues 15-23) bound the peripentonal hexon close enough to the pVIIn1 fragment that the two may be part of an uncleaved pVII with an invisible, flexible linker region (Fig. S6D). Running ModelAngelo on previously published C5 structure also allowed us to identify pVIIn1 in the same location as in our D species structures (Fig. S7) (*32*). Together, this describes a conserved role for pVIIn1 in the human adenovirus capsid.

In HAdV-C5, it was previously shown that the hexon pocket that harbors the C-terminus of pVIn (clusters 2 and 3 in our model described above, Fig. 5A), can instead harbor pVIIn2 in a location-specific manner (*32*). While this was only shown for hexon 2 in HAdV-C5, we reasoned that our sub-3 Å structures of two related viruses, and the unbiased chain assignment, might allow us to extend this analysis to several hexons and also assess whether the preferential binding of VI or VII is conserved across species D viruses. Indeed, with the help of the automated model building, we could assign the density in this pocket to either VI or VII in several hexon chains, and the additional sidechain density of Tyr22 in VII was visually distinguishable from Asn31 of VI in the equivalent position, providing confidence in the assignment (Fig. 5E, Fig. S8A). Since the hexons are homotrimers and each chain forms one pocket, there are twelve pockets in the ASU and all of them have some level of density in the pocket (Fig. 5F). In some pockets, the density was less well defined, and it was not possible to attribute it to either VI or VII. This might be due to higher local flexibility or a mixed population of VI and VII (Fig. S8B). Nevertheless, 6/12 pockets could be assigned to a single species for D36 and 7/12 for D56. Five pockets were assigned to a single species in both D36 and D56, and in all of these, the assignment concurred (Fig. 5F). In summary, this analysis revealed a more extended pattern of “hexon pocket competition” between pVIn and pVIIn2.

## DISCUSSION

Here, we determined cryo-EM structures of two species D human adenoviruses. They are, to our knowledge, the highest resolution adenovirus structures to date, which in conjunction with map-to-sequence automated model building allowed generation of good structural models of surface-exposed capsid regions, and several new assignments of hitherto orphaned protein chains on the capsid interior. Species D is the largest species of human adenoviruses and are exploited as vectors for clinical applications. We studied two species D adenoviruses with distinct medical and biological characteristics: HAdV-D36 is a unique human adenovirus in the sense that it can infect and induce obesity in several animals and is associated with obesity in humans. HAdV-D56 has evolved via recombination, is associated with rare cases of fatal infections in neonates and is considered a promising vector for clinical applications.

Two of the three major capsid proteins, hexon and penton base, have a high degree of sequence identity between D36 and D56. Hence, comparing their structures between D36 and D56 highlights rapidly evolving regions. Hexons are main targets for neutralizing antibodies and contribute to host factor interactions that regulate virus infection, tropism and pathogenisis (*54*). They have evolved to contain seven hypervariable regions (HVRs), which account for much of the hexon protein sequence diversity. Notably, we find that a previous definition of HVR1 is too short since the sequence and structure variability extends beyond it, and we thus propose that a longer sequence is included in a species D “extended HVR1”, HVR1-ext (Fig. 2A). We observe structural differences between D36 and D56 hexons in HVRs 1-ext, 2, 4, 5 and 7 that may affect interactions with host factors. In the penton base, two surface-exposed regions, loop 1 and loop 2, vary between D36 and D56. Loop 2 is well described to contain the conserved, integrin-binding RGD motif that allows cell entry, but loop 1 has not yet been shown to interact with host factors to the best of our knowledge. The variations in loop 1 suggest that it may be a target for e.g. neutralizing antibodies and/or engage in virus-specific host factor interactions other than integrins.

The fibers have the lowest sequence identity of the major capsid proteins, and fiber-based phylogeny clusters D36 and D56 differently than hexon-based phylogeny (Fig. S9). This is consistent with the recombination model of adenovirus evolution, and findings of large variability in D species fiber knob sequence and structure (*55*). Based on key amino acid differences, the D36 knob has previously been suggested to have a unique tissue tropism (*42*). Despite the high resolution of the icosahedral part of our virion structures, even extensive attempts at localized asymmetric reconstruction and flexibility analysis failed to render a higher-resolution structure of the intact fibers. However, structural classification of the D36 fibers at lower resolution indicated an open state of the fiber knob on the intact virion, with possible implications for host factor interactions (Fig. 2C). An open state was not observed in a recent crystal structure of the D36 knob, which resembled a canonical fiber knob in this respect (*56*). While this putative open state would ultimately need to be confirmed through high-resolution structures or orthogonal assays, it is of potential interest given the unique features of D36.

Most of the novel assignments in our structures were mapped to the inner face of the capsids, where the combination of cross-structure comparison, high local resolution, and computational protein identification allowed us to produce a near-complete model of previously unassigned or ambiguous densities (Fig. 6). In fact, only one well-resolved, smaller peptide density was left completely unassigned at the end of our modelling (peptide 4 in D36, Fig. 6D), in addition to some ambiguous VI/VII assignments (Fig. 5F). The general picture that emerged from the structures is that cement proteins frequently bind the inner capsid surface in several places, either separated by unresolved, presumably flexible regions, or proteolytic cleavages. A recent manuscript specifically addressed maturation-related structural changes in the capsid (*35*). Although performed with HAdV-C5, that study and the current one together paint a more complete picture of the complex transitions that cement proteins engage in during adenovirus maturation.

**Figure 6:**
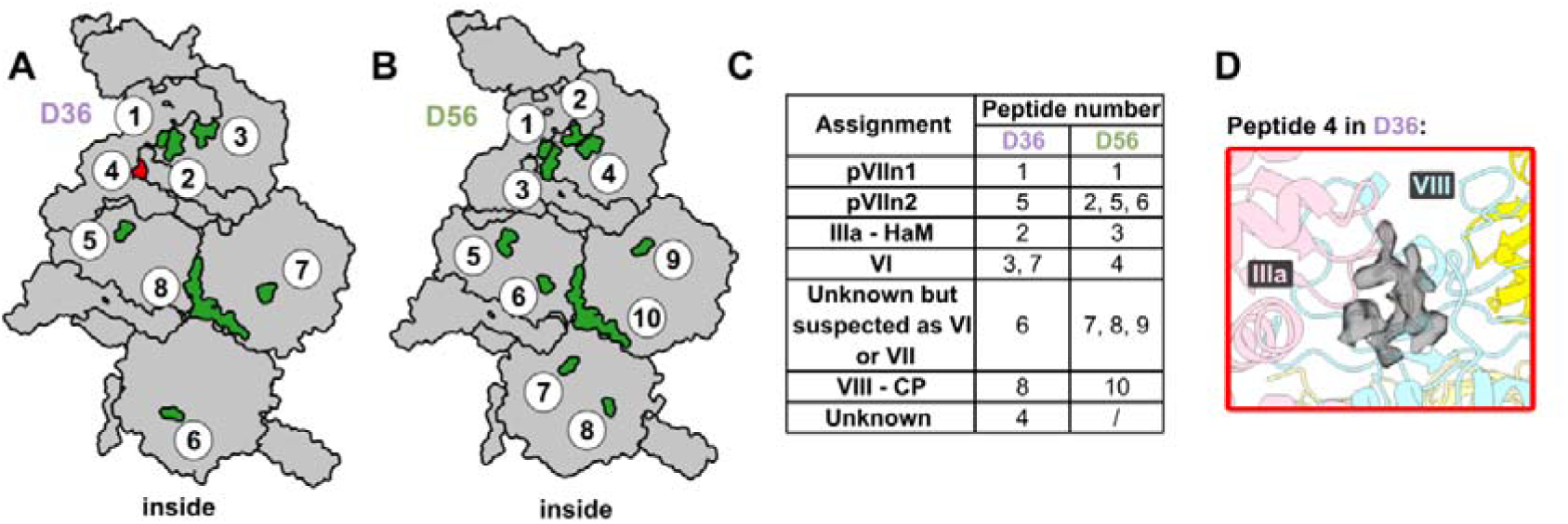
Summary of new chain assignments. (A-B) ASU schematic highlights new polypeptide chains for D36 (A) and D56 (B). Green represents the newly assigned peptides while red the one unassigned. **(C)** Table summarizing peptide assignments for both ASUs. **(D)** Zoomed view of the unassigned peptide 4 of D36 shown as polyalanine sequence in grey in density with its surrounding shown as cartoon.

In our previous structure determination of the enteric adenovirus HAdV-F41, we identified a 24-mer, L-shaped peptide wedged in between hexons H2, H3 and H4. We then tentatively assigned this peptide, which is conserved across several human adenovirus species, to capsid-core bridging protein V (*22*). Here, combining higher-resolution structures with recent software evolution, we revise the assignment of this chain. The peptide was identified as the central peptide of VIII (VIII-CP) in both viruses (Fig. 4). Interestingly, this peptide is cleaved out of the immature pVIII and has not previously been found in any published capsid structure. We believe that the current assignment of the L-shaped peptide as VIII-CP is substantially more reliable, since it was robust across three viruses (D36, D56 and the published C5 map) and two independent software approaches. We note that the assignment of VIII-CP is in agreement with a recent preprint from Gallardo *et al.* (*35*). Since the only density still completely unassigned on the inner face of the capsid of our structures is a short peptide in D36, it now appears likely that capsid-core bridging protein V doesn’t interact with the capsid in an icosahedrally ordered manner. This doesn’t contradict the description of V as a capsid-core bridging protein with capsid-reinforcing properties, but it does suggest that V may instead interact with flexible and hence unresolved parts of the capsid (*57*).

We also uncovered binding of hitherto unresolved sequences of IIIa and VI to the inner face of the capsid. Unlike VIII, the new assignments of IIIa and VI were part of longer, uncleaved chains. Between the motifs that we identified as bound to the icosahedral capsid in an ordered manner, long regions of these chains remain unresolved, presumably due to their intrinsic flexibility. Such arrangements may serve at least three roles: (i) tethering capsid components together for virion assembly (for interactions that are not a result of proteolytic maturation), (ii) modulating capsid stability and disassembly kinetics during and after cell entry, and (iii) providing anchor points in the flexible regions for interactions between capsid and core. The IIIa appendage domain (APD, residues ∼300-400 of ∼560) was the hitherto most C-terminal region resolved bound to the capsid. The fact that the APD is resolved in a single conformation in D36, but not seen in D56, illustrates how tenuous and variable the APD-hexon-VIII interaction is in adenovirus evolution (Fig. 3A-D). On the other hand, IIIa’s hexon-associated motif (HaM), which we identify in this paper, is consistently bound to the peripentonal hexon-IIIa-VIII interface in D36, D56, and C5. The unresolved chain connecting APD and HaM is in principle long enough to place the HaM *in cis* (on the same asymmetric unit) or *in trans* (on the adjacent asymmetric unit), which would indicate it providing intra-hexon or inter-hexon interactions, respectively (Fig. 3E).

Two peptides are cleaved off the N-terminus of core protein VII during virus maturation, pVIIn1 and pVIIn2 (*36*). We identified pVIIn1, which had not previously been localized in any capsid structure, to a highly coordinated environment interacting with the peripentonal hexon and IIIa. This distinct structural role of pVIIn1 provides a possible explanation for the cleavage of pVII at the non-canonical cleavage site that separates pVIIn1 from pVIIn2 (*47*). In addition, we were able to paint a more complete picture of the alternating binding of VI and VII to the same pocket in the hexon cavity. This phenomenon has previously been discussed in terms of a competition for this binding pocket taking place during virus maturation, but unambiguous density assigning individual pockets to VI or VII had so far only been described for one hexon in HAdV-C5 (*28*, *32*, *35*). However, this pocket exists in each subunit of the homotrimeric hexon, and hence twelve times in the asymmetric unit. In our structures, we could assign the density to either VI or VII in six of twelve pockets for D36, and seven of twelve pockets for D56 (Fig. 5F). Importantly, in all five pockets where the density could be assigned a definite identity in both virions, the assignment was consistent between the viruses. In the pockets where the density could not be assigned a definite identity, there was always density for a peptide chain. Hence, the inability to confidently assign them to either VI or VII may be due to some individual virions carrying a chain of VI in that pocket, and other virions carrying a chain of VII in the same pocket, leading to a mixed average structure. Interestingly, two hexons, H1 and H2, were completely assigned in D56, allowing comparisons of the “VI-VII pattern”. H1 has VII-VI-VI, whereas H2 has VII-VI-VII. This indicates that the preference of a given hexon pocket to bind VI or VII is not merely determined by the protein in the neighbouring pockets.

In summary, cryo-EM maps of human adenoviruses D36 and D56 to 2.5-2.6 Å allowed us to build virtually complete models of the icosahedral parts of their capsids. This included variable surface features likely subjected to evolutionary pressure from the immune defence and/or extending the cell and tissue tropism, as well as the complex network of cement proteins on the capsid inner face. Sixteen years after the first, partial structures of adenoviruses, this all but completes the quest to build an atomic model of the mature adenovirus capsid (except for the flexible fibers) (*15*, *16*). Remaining structural questions relate e.g. to inter-species variation and their link to tropism and disease, the structure of the core and its interactions with the capsid, as well as to intracellular assembly and disassembly intermediates, where *in situ* cryo-electron tomography will likely provide new insights.

## Methods

### Virus production and purification

Confluent human-lung adenocarcinoma basal-epithelial cells (A549) were seeded in T175 culture flasks (Sarstedt AG & Co. KG) and incubated overnight at 37°C. The next day, the growth medium [DP, (Dulbecco’s Modified Eagle Medium (DMEM) containing NaHCO_3_ (2g/L) and 0.1 % PenStrep (10 U/mL penicillin + 10 μg/mL streptomycin (Gibco))] supplemented with 5 % fetal bovine serum (FBS, Thermo Scientific)] was removed and 5 mL of DP supplemented with 2 % FBS was added to each flask. The inoculation material (i.m., previously stored from HAdV-D36/D56 infected A549 cells) was freeze-thawed three times in 37°C and –80°C, and 30 μL were added to each flask and incubated for 90 min. The medium with i.m. was aspirated to remove unbound virions and 30 mL of DP supplemented with 2% FBS was added to each flask. After 72 h, the cells were harvested and re-suspended in 6 ml of DP. After three cycles of freeze-thaw, 6 ml of 1,1,1,2,3,4,4,5,5,5-decafluoropentane (Sigma-Aldrich) was added to the cell suspension and shaken vigorously by hand for 2-3 min. The suspension was centrifuged for 5 min at 2000*g, the top layer containing the virus particles was loaded onto a CsCl gradient with densities 1,27 g/mL, 1,32 g/mL and 1,37 g/mL and ultracentrifuged (SW41Ti rotor, OptimaTM L-80 XP Ultracentrifuge, Beckman Coulter) at 77 000*g, 4°C for 90 min. The lower band, which contained the virus particles, was harvested and desalted on a NAP-10 column (Cytiva) in sterile phosphate buffered saline (PBS). The virus prep was concentrated using Amicon® Ultra Centrifugal Filter, 100 kDa MWCO (Merck KGaA, Darmstadt, Germany). The virion concentration was measured with NanoDrop (ND-1000 Spectrophotometer, Saveen Werner). Glycerol was added to a final concentration of 10% and stored at –80°C until further use.

### Cryo-EM sample preparation and data collection

Purified HAdV-D36 virions (2.2 mg/ml) in PBS (pH 7.4) + 5% glycerol and purified HAdV-D56 virions (2.4 mg/ml) mixed with purified recombinant CD46 (Sino Biological; 12239-H08H) in PBS (pH 7.4) + 5% glycerol for 15 min on ice were used for this work. Sample (3 µl) were applied on glow-discharged Quantifoil Cu R200 2/2 grids and vitrified in liquid ethane using Vitrobot plunge freezer (Thermo Fisher Scientific) with following parameters: 22°C, 80% humidity, blot force –15, blot time 3s, with triple sample application for HAdV-D56-CD46 (*58*). All data were collected using a 300kV FEI Titan Krios transmission electron microscope (Thermo Fisher Scientific) equipped with Falcon 4i direct detector and Selectris energy filter. A total dose of 30 e-/Å^2^ was used at pixel size of 1.167 Å with a defocus ranging between –0.5 and –3 µm.

### Cryo-EM data analysis

Data were processed using Relion 5 (*59*). Per-micrograph motion correction was performed using MotionCor2 and contrast transfer function (CTF) was estimated using CTFFIND 4.1, through Relion (*60*, *61*). For HAdV-D36, particles were picked after training Topaz neural network on a subset of micrographs to then perform automatic picking on the whole data set (*62*). In the case of HAdV-D56, particles were manually picked. Picked particles were used for reference-free 2D classifications. Well-resolved classes were combined to performed 3D classification using the structure of HAdV-F41 (EMD-11111, (*63*)) low-pass filtered 60Å as a reference and applying I3 symmetry. For HAdV-D36, after extensive 2D classifications, all particles classified in one 3D class while for HAdV-D56, a 3D class composed of 62% of the particles was kept and used for further refinement. Only very weak CD46 density was seen in the HAdV-D56 reconstructions at all steps, indicating binding far below stoichiometric levels. Three-dimensional refinement was performed using the 3D classification class map low pass filtered to 60 Å. Both viruses initially refined to 3.8 Å resolution as calculated through gold standard Fourier Schell Correlation (FSC) (threshold 0.143). Further refinements were performed: CTF refinement, Bayesian polishing (*43*) and Ewald sphere correction (*44*) leading to an improved resolution of 2.5 Å for HAdV-D36 and 2.6 Å for HAdV-D56-CD46, calculated using the gold standard FSC. Local resolution maps were obtained through local resolution estimation jobs in CryoSPARC v5.0.6 (*64*).

Localized reconstruction (*65*) was performed, using Relion implemented in Scipion (*66*), on the fiber in HAdV-D36. The general pipeline consisted of using Scipion to localize the region of interest on viral particles by giving a set of coordinates which were then extracted as subparticles. 3D classifications without alignment were performed on 542 852 subparticles with C3 symmetry and a tight mask around the fiber. The major class was used for further 3D refinement and led to an 11 Å resolution volume.

### Model building and analysis

A final asymmetric unit cropped from the main virion map was used to perform model building using ModelAngelo implemented in Relion 5 (*45*). A fasta file containing the whole viral proteome was provided for both viruses. Manual correction and fitting were performed using Coot (*67*). Refinements were performed using Phenix (*68*). Validation metrics were obtained through Phenix comprehensive validation tool. FindMySequence was used to determine protein identity of HAdV-D36, D56, F41 and C5 (*50*). Asymmetric units were cropped out of our whole virion maps and the previously published maps (C5: EMD-7034, (*32*); F41: EMD-11108, (*22*)) and poly-alanine models were generated. Fasta sequences of whole viral proteome were used to perform assignments by FindMySequence. P-values for each entry were extracted: chain identities were attributed for p≤10^-1^ while chains with p≥10^-1^ remained unassigned. Additionally, ModelAngelo model building was performed on the HAdV-C5 map, providing again the whole viral proteome as a fasta file.

Figures including the model and/or electron densities were generated using ChimeraX (*69*). Sequence alignments were done using Cluster Omega Multiple Sequence Alignment (*70*) and ESPript 3.2 (*71*). Figures were put together in Inkscape v1.4.4.

## Data availability

EM maps and models are available on EM Data Bank and Protein Data Bank: HAdV-D36: PDB ID 34YT and EMD-100275; HAdV-D56: PDB ID 34XP and EMD-100226.

## Acknowledgements

We would like to thank members of the Carlson lab for constructive criticism on the draft, as well as Max Renner for his advice on localized reconstruction in Scipion. M.N.S. was funded by a Kempe foundation postdoctoral fellowship (grant SMK21-0075) and a Marie Sklodowska-Curie Actions fellowship (European Commission, grant number 101149116). We also acknowledge funding from the Swedish research council (grants 2021-01145, 2023-02664 and 2024-00390 to L.A.C., and 2023-01831 to N.A.), Umeå University Medical Faculty (strategic grant to L.A.C.), the Knut and Alice Wallenberg Foundation (grant 2024.0039 to L.A.C.), the Swedish Cancer Society grant (grant 22 2005 Pj to NA), the European Union (grant 101098647 to N.A.), ZonMW Off-Road (grant 04510242410069 to K.R.) and NWO XS (grant OCENW.XS26.1.159 to K.R.).

## SUPPLEMENTARY FIGURES

**Figure S1:**
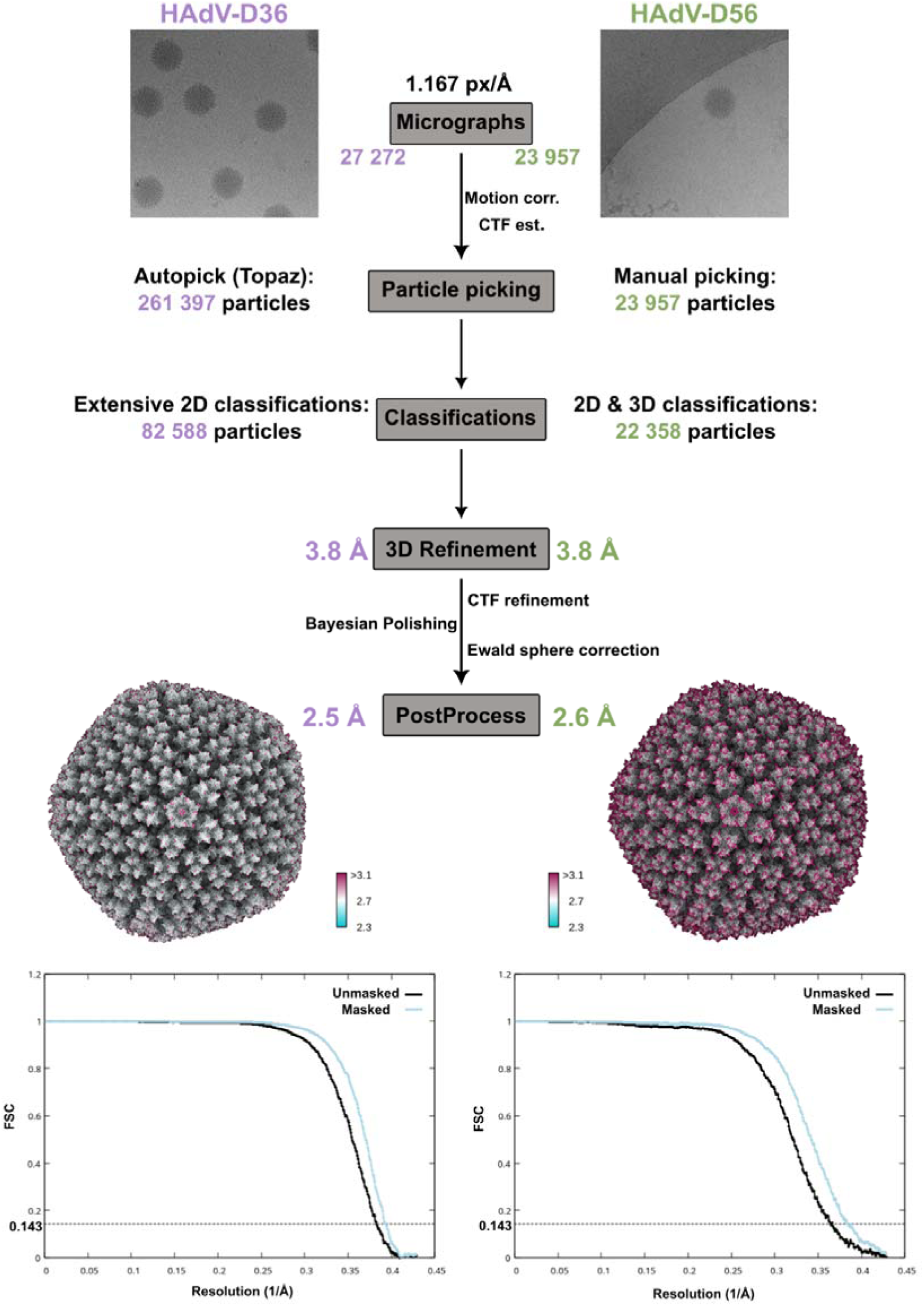
Cryo-EM image processing of HAdV-D36 and D56. Local resolution maps are displayed above FSC curves for each data set.

**Figure S2.**
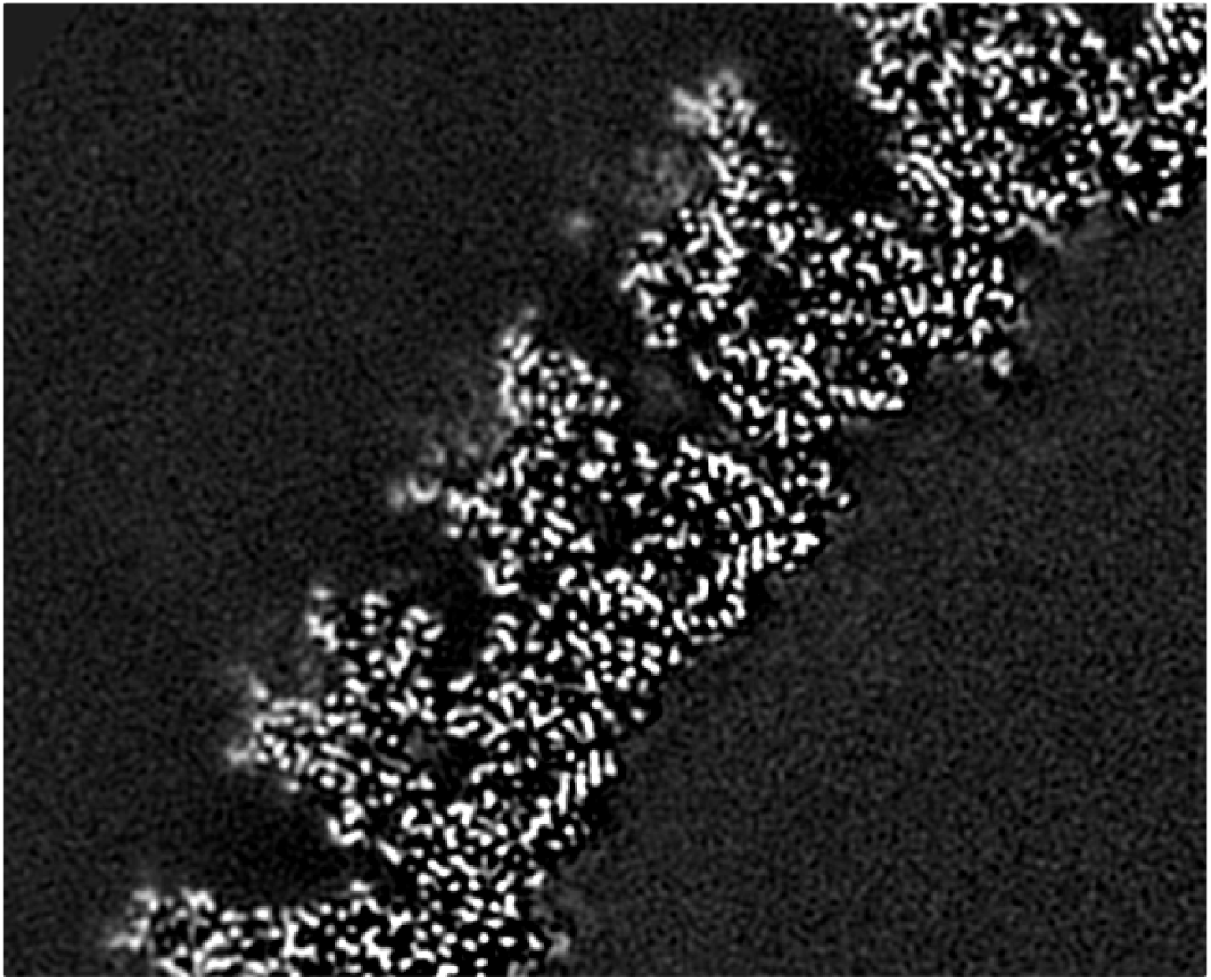
– 2D slice through HAdV-D56 with CD46 volume.

**Figure S3:**
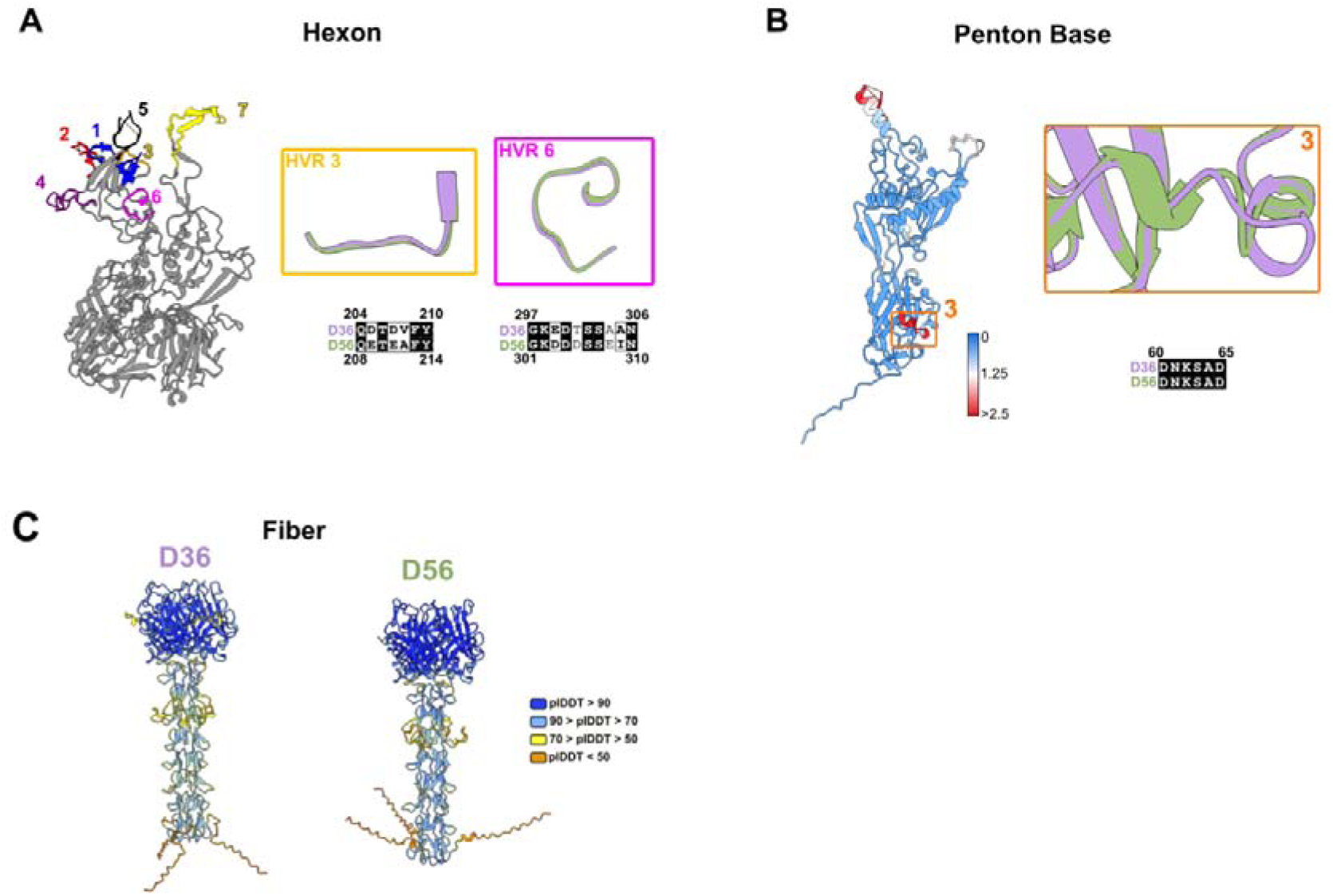
Additional data on major capsid proteins comparison. **(A)** Hexon structure highlighting in color the different HVRs. Next to it, HVRs 3 and 6 are shown as cartoons with D36 in purple and D56 in green, including sequence alignments. **(B)** Superposition of penton base structures from HAdV-D36 and D56 colored according to RMSD. Area 3 represents residues 60-65. Next to it, zoomed view of areas 3, with D36 in purple and D56 in green and sequence alignments of the region underneath. **(C)** AlphaFold 3 predicted structure of the D36 and D56 fibers, colored by model confidence score (pLDDT) as per color legend.

**Figure S4:**
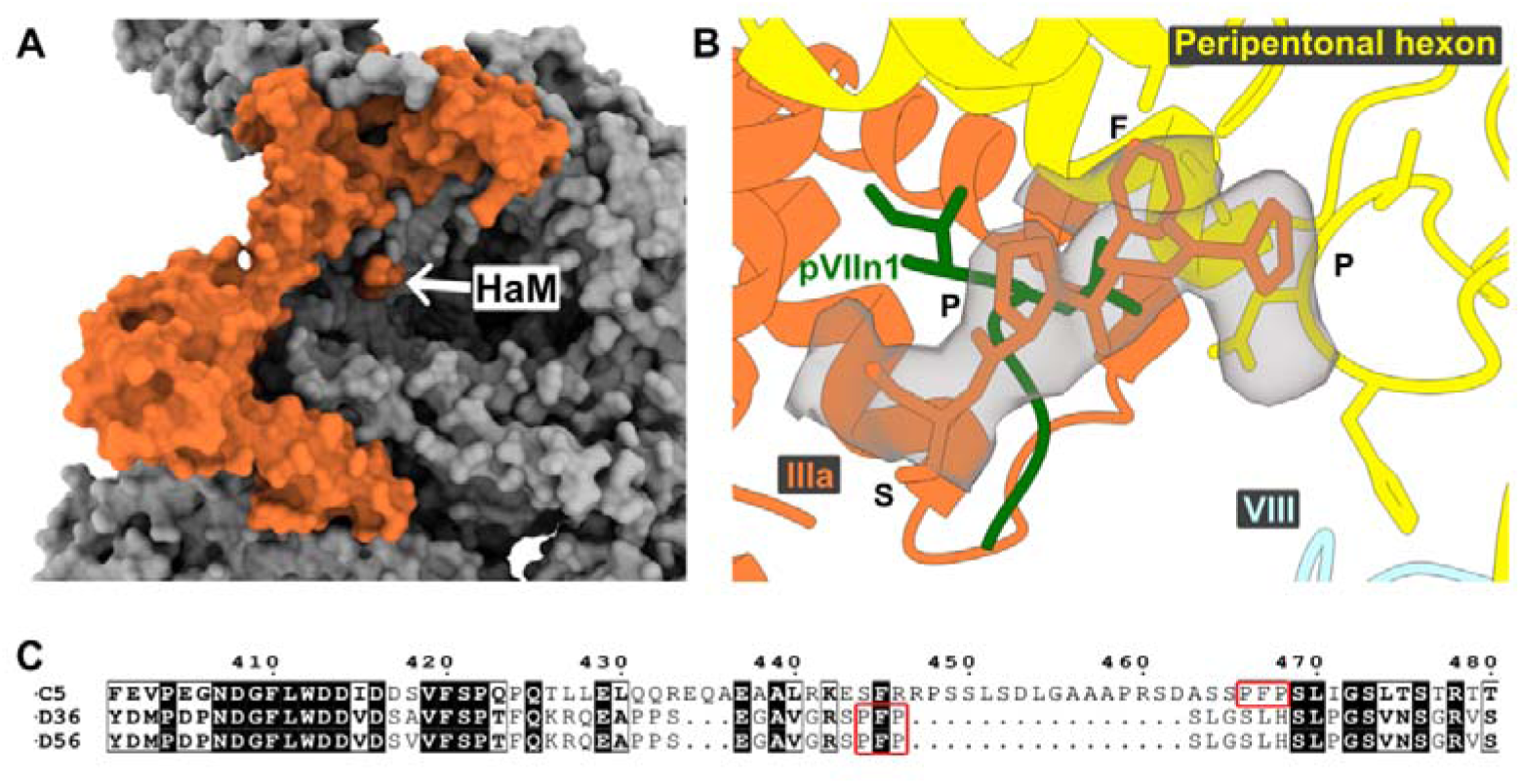
HaM in HAdV-C5. **(A)** Surface representation highlighting the position of IIIa on the inner face of the capsid, from models built by ModelAngelo into the map (EMDB 7034) (*32*). **(B)** Zoom in on the HaM (orange sticks) in the map density, with interacting proteins shown as cartoons. **(C)** Sequence alignment of IIIa for C5, D36 and D56. The red boxes highlight part of the conserved HaM sequence.

**Figure S5:**
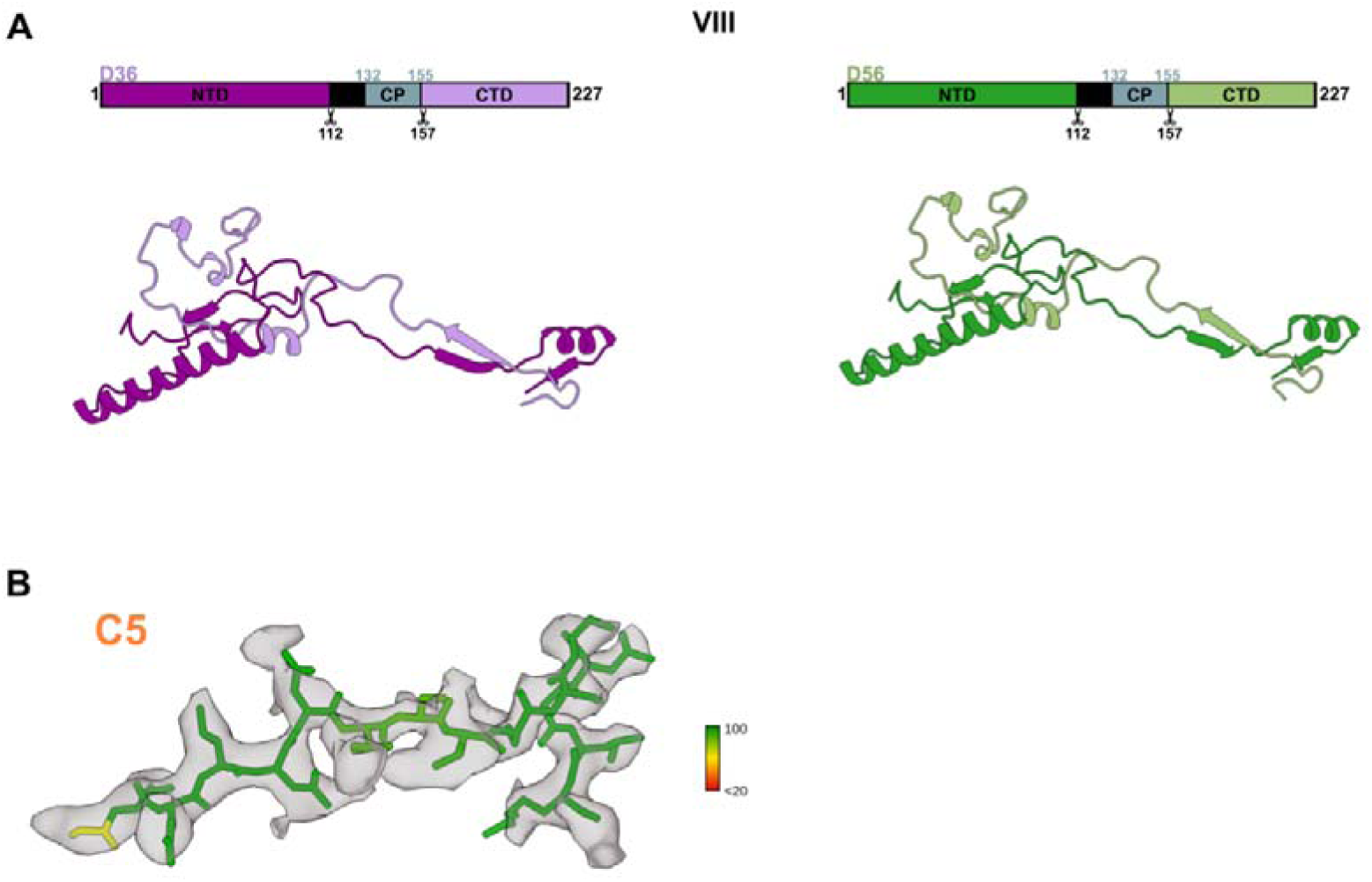
Additional information on VIII. **(A)** Domain diagrams of VIII in D36 and D56, with unbuilt sequence in black. Below, cartoon representations of the NTD and CTD domains. **(B)** HAdV-C5 VIII-CP model in density with residues colored according to ModelAngelo confidence score.

**Figure S6:**
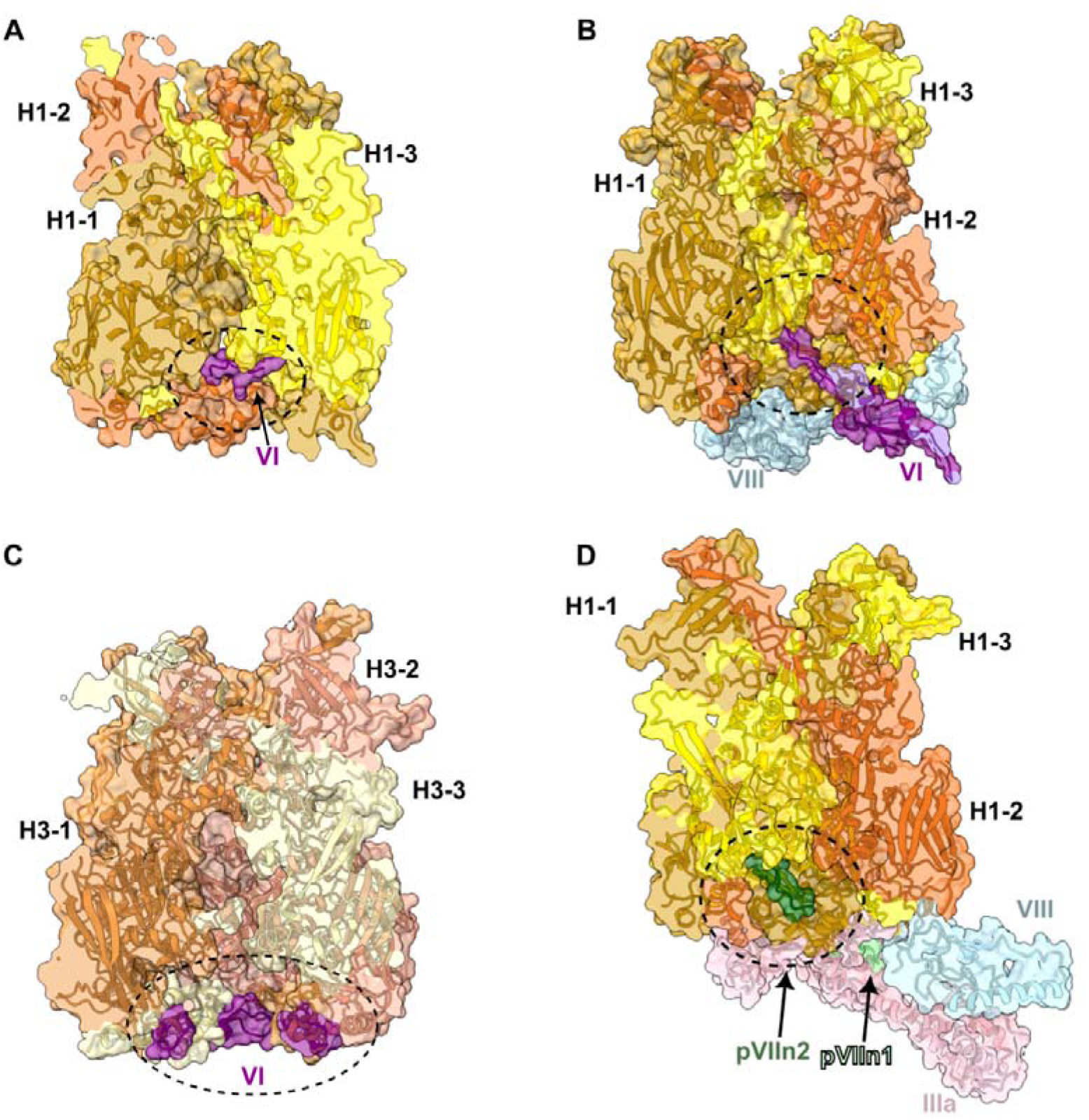
Localization of fragments of VI and VII in the hexon. (**A-B**) Semitransparent surface and cartoon representation of the D36 peripentonal hexon, highlighting cluster 1 (A) and cluster 2 (B) of VI (purple). The numbering of clusters 1 and 2 comes from main figure 5A. **(C)** As A-B, but highlighting cluster 4 of VI (purple). **(D)** As A-B, but highlighting pVIIn1 (light green) and pVIIn2 (dark green).

**Figure S7:**
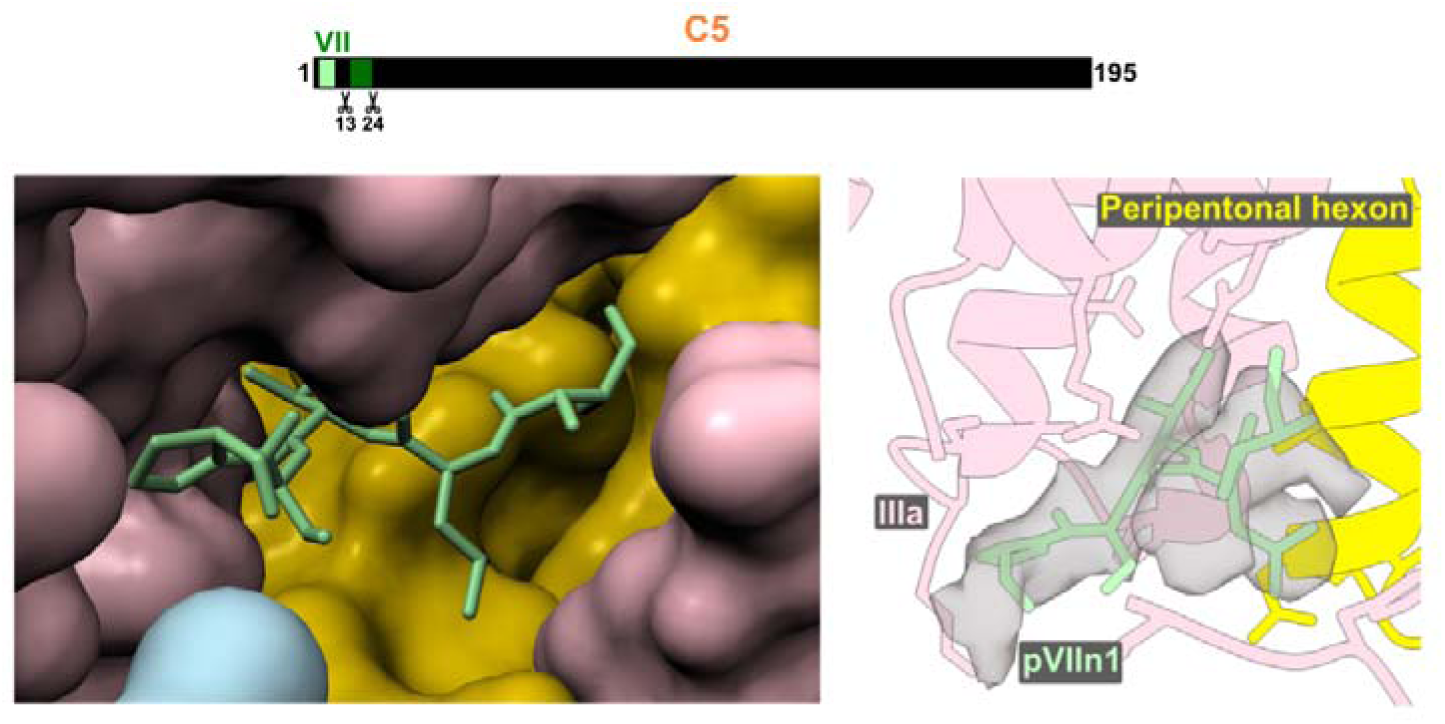
pVIIn1 in HAdV-C5. pVIIn1 fragment represented as light green stick in interaction with protein IIIa and peripentonal hexon, as surface with next to it a cartoon representation showing density for pVIIn1. Bar represents the protein sequence highlighting in light green for pVIIn1 and dark green for pVIIn2.

**Figure S8.**
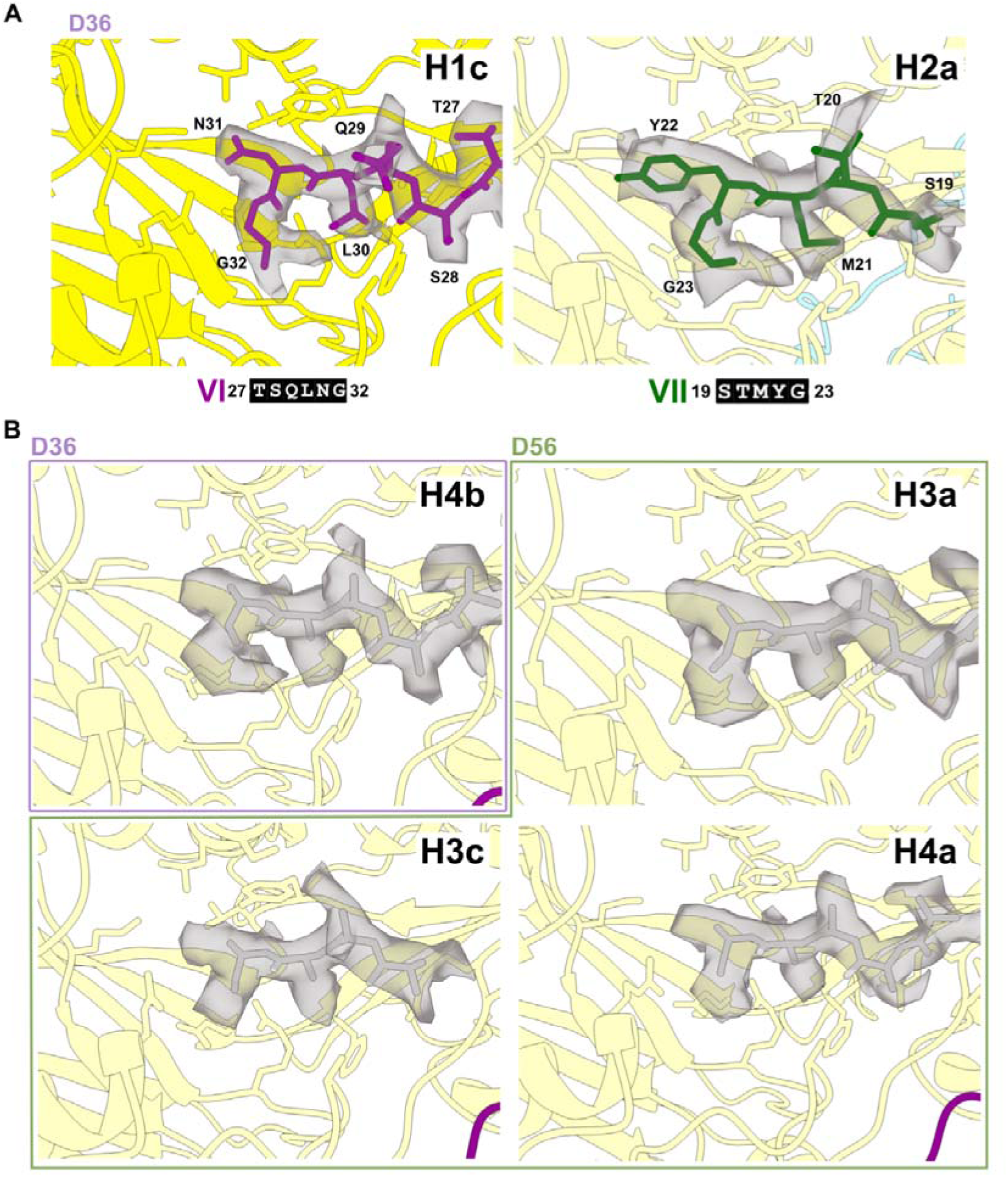
– Additional information on peptides occupying the hexon pocket. **(A)** Zoom on two pockets of D36 carrying either pVIn or pVIIn shown as sticks in their respective density while surroundings are represented as cartoon and sticks. Sequence of the visible peptide is shown below. **(B)** Zoom on the hexon pocket in D36 and D56 where density was not resolved enough to distinguish between VI or VII. Unassigned peptide is shown as a polyalanine sequence in grey with respective density and surroundings are shown as cartoon with 4 residues as sticks.

**Figure S8:**
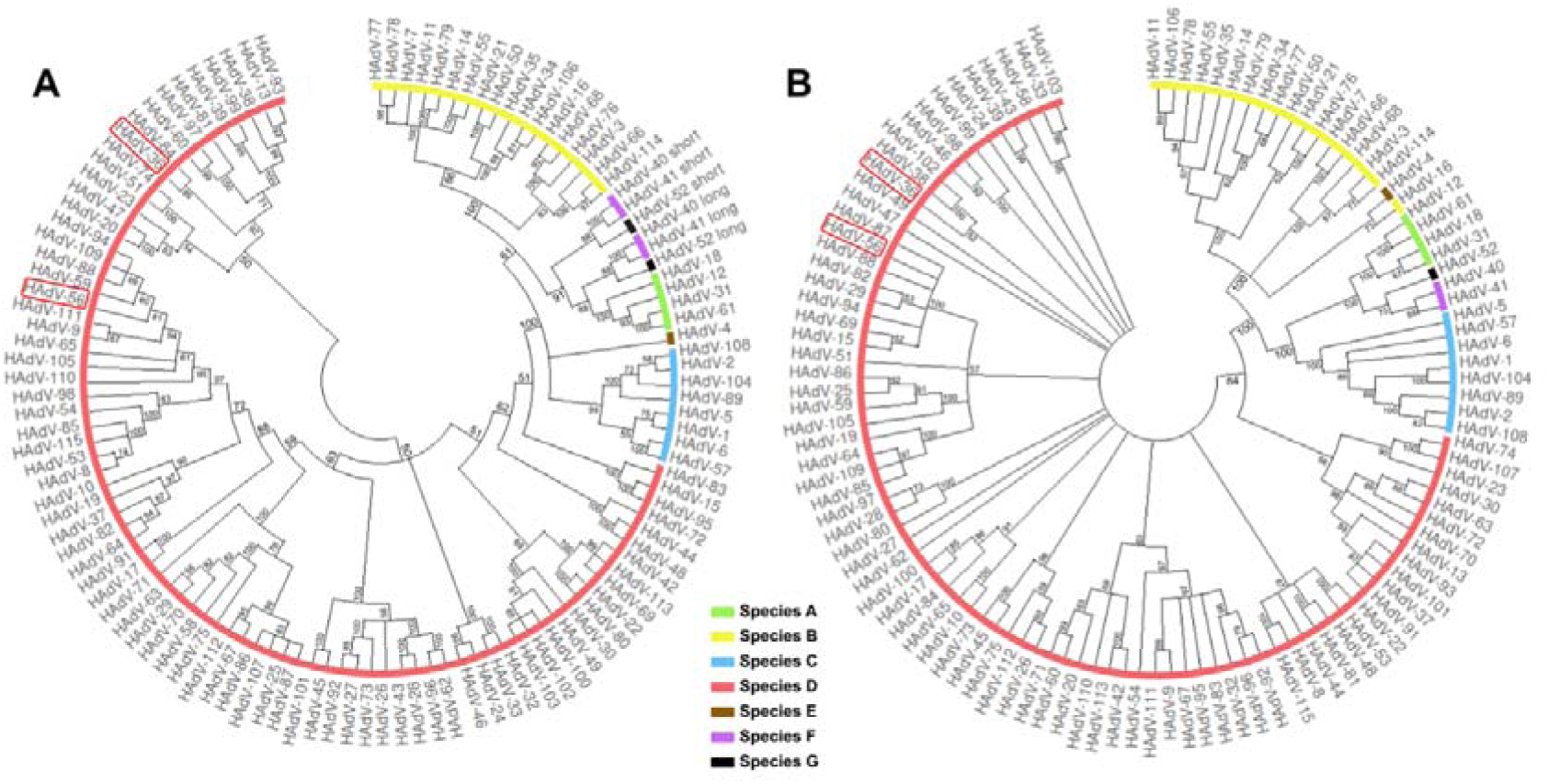
Phylogeny of human adenoviruses based on fiber and hexon sequences. Phylogenetic tree of human adenoviruses based on coding sequences for the fiber (A) and hexon (B). HAdV-D36 and HAdV-D56 are marked with red boxes.

## SUPPLEMENTARY TABLES

**Table S1:**
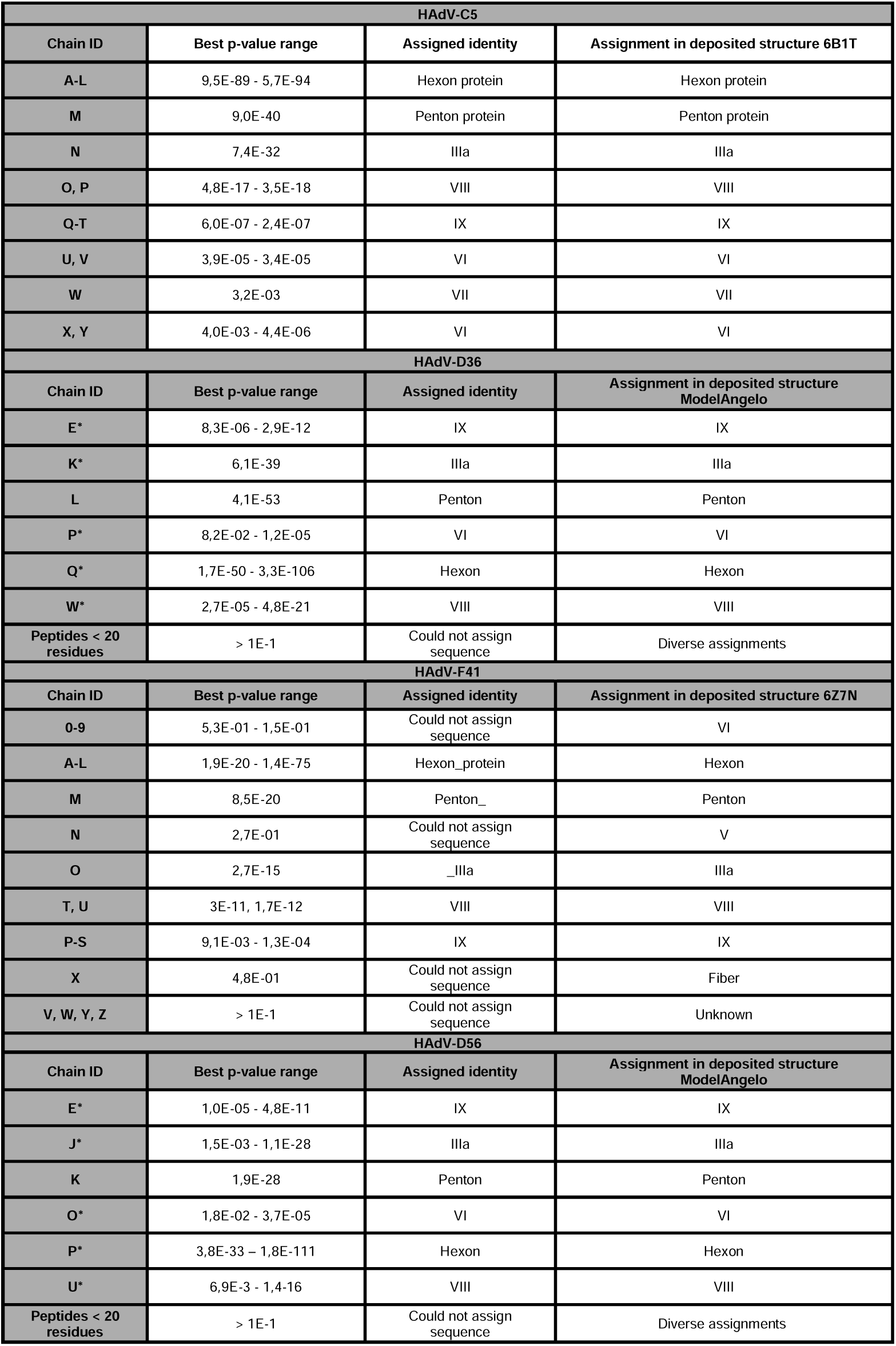
Chain assignment by findmysequence of HAdV-C5, –D36, – F41, and –D56 models based on their respective cryo-EM map. * = pooled chains apart from those that could not be assigned.

**Table S2.** – Data collection and model building and refinement statistics.

| **Sample** | **HAdV-D36** | **HAdV-D56** |
|---|---|---|
| **Data collection** |  |  |
| Magnification | 105 000 | 105 000 |
| Pixel size (Å) | 1.167 | 1.167 |
| Voltage (kV) | 300 | 300 |
| Total dose (e<sup>-</sup>/Å<sup>2</sup>) | 30 | 30 |
| Defocus range (µm) | -0.5 to -3 | -0.5 to -3 |
| Micrographs | 27 272 | 23 957 |
| Symmetry | I3 | I3 |
| initial particles number | 261 397 | 22 358 |
| final particle number | 82 588 | 12 849 |
| map resolution (Å) | 2.54 | 2.61 |
| FSC threshold | 0,143 | 0.143 |
| Map sharpening B factor (Å<sup>2</sup>) | -87.3 | -70.3 |
| **Model composition (Asymmetric unit)** |  |  |
| Non-hydrogen atoms | 100 190 | 99 605 |
| Protein residues | 12 785 | 12 797 |
| Number of chains | 44 | 46 |
| **R.m.s deviations** |  |  |
| Bond lengths (Å) | 0.003 | 0.003 |
| Bond angles (°) | 0.532 | 0.544 |
| **Validation** |  |  |
| MolProbility score | 1.89 | 1.87 |
| Clashscore | 9 | 8.43 |
| Rotamer outliers (%) | 2.51 | 2.31 |
| Map-to-model CC (masked) | 0.85 | 0.86 |
| Ramachandran Plot: |  |  |
| Favoured (%) | 97.47 | 97.26 |
| Allowed (%) | 2.52 | 2.74 |
| Outliers (%) | 0.01 | 0 |

